# Beyond The Plate Reader: Developing an Invertase-Free Glucometer-ELISA for Detecting Drug and Endotoxin-induced Interleukin-6 Release

**DOI:** 10.64898/2026.11.27.769828

**Authors:** Saba Parveen, Gurugubelli Prem Krithika, Shrawan Kumar, Arunansu Talukdar, Mrittika Sengupta, Souradyuti Ghosh

## Abstract

The enzyme-linked immunosorbent assay (ELISA) is a gold standard method for detecting clinical biomarkers or disease quantification. However, its dependence on centralized instruments such as microplate reader limits its widespread deployment in resource-constrained settings. Aligning the response of ubiquitous, off-the-shelf glucometers with that conventional ELISA enzyme i.e., horseradish peroxidase (HRP) would eliminate the need for plate reader by enabling disease diagnosis and biomarker monitoring at remote locations. Towards this objective, we herein report a first-of-its-kind portable glucometer-coupled ELISA platform. In this work, the conventional spectrophotometric endpoint of HRP-based ELISA is replaced with a redox-mediated electrochemical readout compatible with glucometer. The modified assay keeps the ELISA workflow unaltered, instead replacing standard chromogenic substrate (ABTS or TMB) by potassium ferrocyanide, which gets oxidized by HRP to produce potassium ferricyanide, triggering a quantifiable electrochemical signal in glucometer. After validating proof-of-concept using recombinant HRP (limit of detection or LOD 2 nM), we demonstrate that presence of ascorbic acid as adjuvant mediates ferricyanide recycling improved LOD to 1 aM. The assay effectiveness was further evident from successfully detecting interleukin-6 (IL-6) (LOD 0.1 pg/mL and 0.001 pg/mL in absence and presence of ascorbic acid) with better sensitivity than respective colorimetric readout (LOD 1 pg/mL). Presence of glucose or serum did not affect the assay performance, showing over 90% recovery in IL-6 sensing over 1 – 1000 pg/mL range. Additionally, glucometer-ELISA closely correlated with standard chromogenic ELISA response for monitoring IL-6 release in dose-dependent anti-cancer drug or endotoxin exposure in a cell culture model. This study thus opens up possibilities of repurposing personal glucometers as versatile and ultrasensitive biosensing platforms with scope of integrating into a limited-resource-friendly disease detecting applications.

## 1. Introduction

Enzyme-Linked Immunosorbent Assay (ELISA) is a widely established immunoassay platform and is often considered the gold standard for target analyte (predominantly non-nucleic acid-based ones) detection in a given sample due to high sensitivity and specificity ^1^. In its standard format, ELISA is read through chromogenic substrate generation by antibody conjugated enzyme (horseradish peroxidase or HRP), where the color is then quantified by ELISA reader or multimode readers. However, its dependence on expensive equipment such as microplate readers (for colorimetric or fluorescence readout) is in contrast with REASSURED criteria ((Real-time connectivity, Ease of specimen collection, Affordable, Sensitive, Specific, User-friendly, Rapid and robust, Equipment-free or simple, and Deliverable) set by World Health Organization (WHO). This limits its use in decentralized, resource-limited settings, potentially causing missed critical patient care. Consequently, the development of portable and cost-effective readout strategies while retaining the established immunochemical recognition principles of ELISA would be an important direction in molecular diagnostics.

Towards this objective, research groups have successfully developed various alternatives for conventional ELISA. The efforts to improve the accessibility of traditional ELISA are classified into two broad strategies. The first involved redesigning the physical assay platform such as use of smart-phone based optical detection ^2^. The second approach made ELISA more cost-effective by reducing reagent use and easy handling, such as forgoing the 96-well plate format and designing a nitrocellulose paper-based assay as a low-cost alternative. In this, the colorimetric signal was quantified using a desktop scanner ^3^. Other innovations include paper/polymer hybrid-based microfluidic microplate assay ^4^ or a flow-through membrane immunoassays driven by vacuum-driven fluid transport ^5^. Another approach is the use of electrochemical ELISA where the traditional chromogenic substrate for HRP is replaced by electrogenic 3,3’,5,5’-Tetramethylbenzidine (TMB), with assay readout being measured using portable potentiostats ^6^. These ingenious developments demonstrated that ELISA measurements should not necessarily be restricted by conventional, centralized plate reader. Despite reducing the overall cost, however, these methods are still reliant on portable albeit expensive, dedicated equipment (such as flow pump or potentiostat), controlled processing, or specific reagent use, restricting their use in low resource areas. Therefore, innovating even more inexpensive or frugal methodologies would help the cause of democratizing healthcare for a technology as crucial as ELISA.

An alternate approach of making ELISA more accessible is through personal glucometer. Glucometers as non-glucose measuring analytical devices have lately attracted considerable attention due to their operational simplicity, affordability, portability, and widespread availability, making them extremely useful for resource-limited settings and aligning molecular biosensing with REASSURED criteria. These workflows cause antibodies conjugated to transducing invertase or glucoamylase enzymes converging on analytes already bound to immobilized antibodies in a sandwich format ^8^ ^9^. Subsequently, these transducer enzymes are exposed to their suitable substrates (sucrose or starch, respectively), generating glucose, and leading to a quantitative glucometer signal. While these innovations have advanced the cause of accessible disease diagnostics, these approaches rely on chemical conjugation of the transducer enzyme (such as invertase or glucoamylase), limiting their potential.

Towards using glucometers as readout devices for ELISA, an alternative yet completely untested approach would be to modify the substrate chemistry itself without changing the established workflow. This would retain both standardized antibodies as well as HRP while enabling the enzyme (HRP)-linked reaction to generate a signal measurable using a glucometer. The working mechanism of glucometer is reliant on glucose oxidase or glucose dehydrogenase-mediated glucose oxidation that is “electrochemically coupled” with ferrocyanide/ferricyanide redox mediator, ultimately facilitating electron transfer to the electrode strip. This suggested that a potassium ferricyanide presence, originating with or without an enzymatic redox reaction should lead to glucometer signal. We therefore hypothesized that HRP-mediated ferrocyanide to ferricyanide generation should in principle be translatable into glucometer readout. Consequently, the presence of the target analyte, and hence increased HRP activity, should produce a higher electrochemical response than target-free controls, enabling us to distinguish between target-positive and target-negative samples. If successful, this approach should enable glucometer-mediated detection of standardized ELISA assays without requiring to modify its core components (antibody or HRP), any need for chemical conjugation, or changing either the commercial glucometer and its electrode strips.

To evaluate this possibility, we investigated glucometer-coupled ELISA strategy in which the conventional colorimetric ELISA substrate pathway is replaced with the potassium ferrocyanide based signal-generation chemistry, allowing the analytical response to be measured using a glucometer rather than a conventional microplate reader. Since potassium ferrocyanide as an HRP substrate for ELISA remain untested, we first probed if HRP-mediated ferrocyanide to ferricyanide generation triggered a glucometer response. After the confirmation of HRP-dependent glucometric signal generation, this approach was integrated into a conventional ELISA workflow and analytically evaluated (vis-à-vis standard colorimetric readout) using a commercially available IL-6 ELISA kit. Finally, the optimized assay was applied to mammalian cell culture samples to assess its ability to detect IL-6 under anticancer drug (doxorubicin, DOX) and bacterial antigen (LPS)-induced inflammatory response. Simply altering the chemical substrate while avoiding chemical conjugation, this study integrates glucometer into standard antigen-antibody recognition and ELISA workflow, thus making it suitable for limited-resource molecular diagnostics.

## 2. Materials and methods

### 2.1. Materials

Horseradish peroxidase (HRP) (cat # RABHRP3-600UL) was purchased from Sigma-Aldrich. Potassium ferrocyanide (K_4_[Fe(CN)_6_]·3H_2_O) (cat # 32294), L – ascorbic acid (AA, cat # 32488), potassium phosphate monobasic (KH_2_PO_4_) (cat # 54358), ABTS (2,2’-Azino-bis (3-ethylbenzothiazoline-6-sulfonic acid) diammonium salt (cat # 40157), tween 20 (cat # 23610), citric acid (cat # 36890), and bovine serum albumin (BSA) (cat # 85171) were purchased from SRL. Phosphate-buffered saline (PBS) (cat # ML023-500ML) was purchased from HiMedia. Hydrogen peroxide solution (cat # Q18755), 30%, was purchased from Qualigens. Mouse IL-6 DuoSet ELISA kit (cat # DY406-05) was purchased from R&D Systems. For all the analysis experiments, a personal glucometer, such as Dr. Morepen Gluco One (model no: BG-03, licence no: MFG/IVD/2021/000034 and lot no: AIK237) and its manufacturer-designated strips, was sourced locally. All experiments used type I water. All concentrations below are final concentrations in the actual process or reaction unless stated otherwise.

### 2.2. Colorimetry assay of HRP activity

Recombinant HRP enzyme (stock concentration: 45000 nM) was reconstituted in 50 mM potassium phosphate buffer pH 6.0 supplemented with 1% BSA and serial diluted for the desired concentration. The peroxidase like actvity of horseradish peroxidase (HRP) was assessed by mointoring the hydrogen peroxide (H_2_O_2_) dependent oxidation of 2,2’-azino-bis (3-ethylbenzothiazoline-6-sulfonic acid) (ABTS) diammonium salt. ABTS working concentration was prepared in citrate phosphate buffer (CPB) pH 5.0. All colorimetry reaction was done in citrate phosphate buffer (CPB) pH 5.0 using ABTS at 1.8 mM, and hydrogen peroxide (H_2_O_2_) 10 mM. Solutions were prepared fresh immediately before each experiment.

#### 2.2.1. General method for glucometer measurement

For glucometer measurement, 1 µl of the relevant reaction mixture was added onto a parafilm and picked up by an unmodified glucometer strip electrode for readout. For each reading, fresh strip was utilized.

### 2.3. Glucometer measurement of HRP catalysed ferrocyanide oxidation

Reactions were conducted in potassium phosphate buffer pH 6.0, reaction mixture contain potassium ferrocyanide (4 mM), H_2_O_2_ (5 mM), and HRP concentration varrying from 200 nM – 1 pM range. 100 µl of reaction mixture was prepared and the reaction was carried out at room temperature. HRP-negative reactions contained all reagents as above except enzyme. After 5 min of H_2_O_2_ addition in reaction mixture, the glucometer readings were recorded using a standard digital glucometer as described above.

### 2.4. HRP signal enhancement with ascorbic acid (AA)

For signal enhancement, parallel reactions were performed as mentioned in section 2.3 where 0.5 mM AA was added to the reaction mixture. All other component were identical as mentioned in section 2.3. Glucometer reading was taken after 5 min as decribed above.

### 2.5. ELISA and glucometer-based ELISA readout for IL-6 detection

Recombinant IL-6 standrard provided with the commercial ELISA kit (R&D Systems) were prepared and analysed according to the manufacturer’s instructions. Plate coating, detection and incubation steps were performed according to the manufacturer’s instructions and analysed by the microplate reader at 450 nm. For evaluation of glucometer-based ELISA using glucometer-compatible substrate, the same IL-6 standards were processed following the manufacturer’s ELISA protocol, with all steps maintained up to the manufacturer-provided antibody-HRP conjugate incubation. For colorimetry, the well were then added with manufacturer provided proprietory colorimetric reagent (most likely ABTS), followed by stop solution. For glucometer readout, the conventional ELISA substrate was replaced with potassium ferrocyanide (final 4 mM) in potassium phosphate buffer pH 6.0 (10 mM) with H_2_O_2_ (5 mM). In glucometer-based ELISA, there was no stop solution, Glucometer reading was recorded within 5 minute of ferrocyanide substrate addition as described above.

### 2.6. THP-1 cell culture, differentiation, treeatment with LPS and DOX for IL-6 quantification

Human THP-1 monocytes were cultured in RPMI-1640 medium supplemented with 10% heat-inactivated fetal bovine serum (FBS) and seeded at 1 × 10^6^ cells were treated with 100 ng/ml phorbol-12-myristate-13-acetate (PMA) for 24 h for differentiation, followed by washing with medium of same volume, and then rested in fresh medium for further 24 h. Resting machrophages were then stimulated with different amount of lipopolysaccharide (LPS) dissolved in PBS (0.1, 0.5, 1, 2, 10 µg) for 24 h from a LPS stock (1 mg/mL in PBS).

For DOX treatment, resting macrophages cells were treated with DOX (25, 50 and 100 ng/ml) for 24 h. After 24 h, the LPS and DOX treated medium was removed and replaced with fresh medium, and cells were incubated for 48 h to allow cytokine release. The medium was then collected and the level of IL-6 in the culture supernatant or in serum were quantified by ELISA using commercial IL-6

ELISA kit (R&D Systems) absorbance (450 nm) and the glucometer based ELISA readout system.

## 3. Results and Discussion

### 3.1 Design of experiments

To establish a glucometer-compatible HRP-based ELISA, we first probed whether optimized the enzymatic reaction conditions governing HRP-catalyses oxidation of potassium ferrocyanide in the presence of H_2_O_2_, and if that generates a glucometer response. The optimization was performed by maintaining a fixed concentration of 50 nM HRP, 4 mM ferrocyanide, and 5 mM H_2_O_2_ (concentrations derived from our earlier work on glucometer measurement of DNAzyme activity^10^). We investigated whether these would generate a robust glucometer signal distinguishable from HRP-negative control. The HRP activity was monitored using personal glucometer after 5 min time course of the reaction (Fig. 1). The detection strategy relies on the peroxidase catalytic activity where HRP enzyme catalyses the oxidation of potassium ferrocyanide into potassium ferricyanide in presence of H_2_O_2_ (Fig. 1). Potassium ferricyanide generated from HRP oxidation during the reaction time would be translated by the device into a quantifiable glucometer reading, thereby enabling measurement of HRP activity using an off-the-shelf low-cost glucometer.

**Fig. 1.**
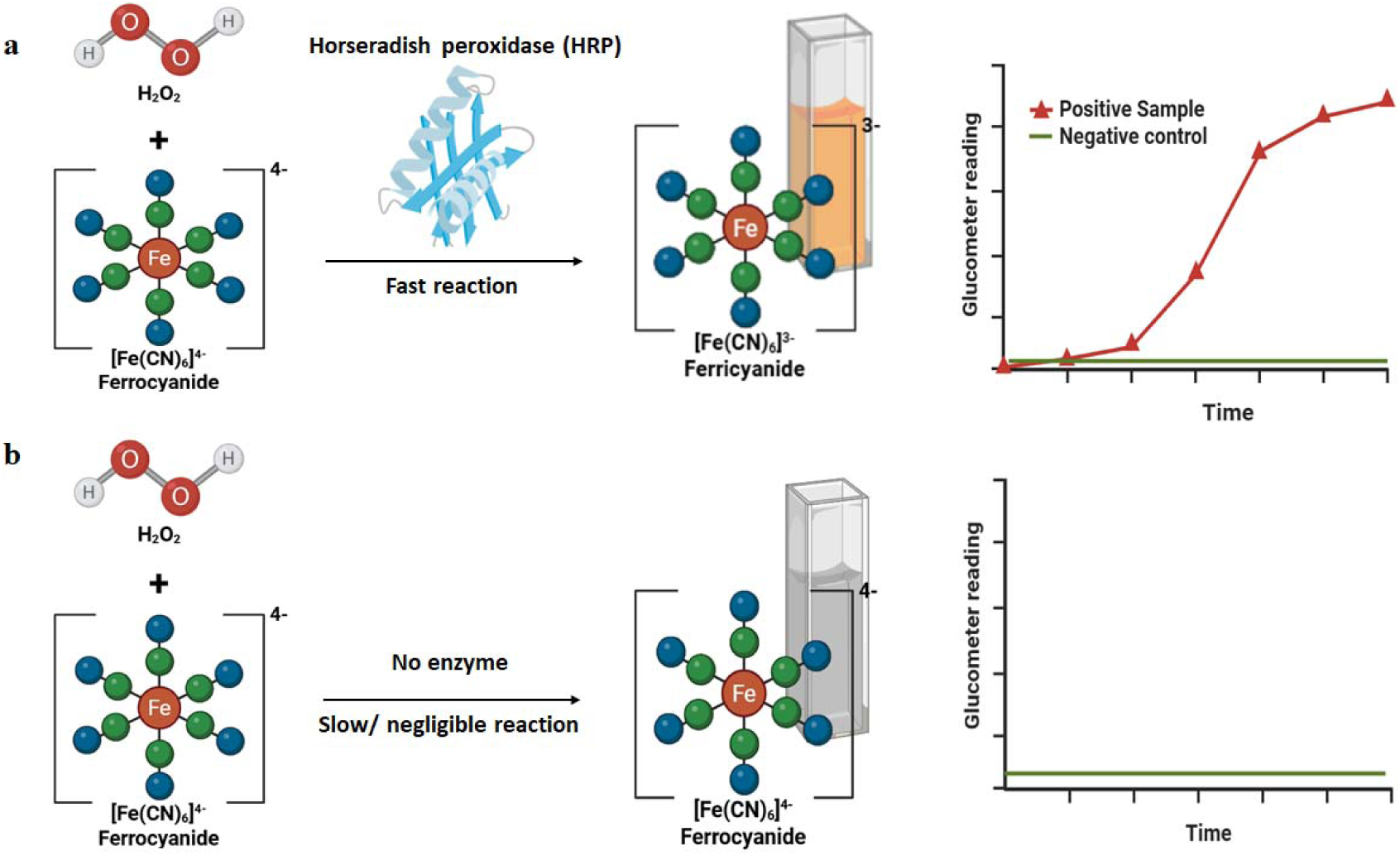
Functional principle and experimental schematics of the HRP-mediated conversion of ferrocyanide to ferricyanide and its glucometer readout. (a) In the presence of horseradish peroxidase (HRP), the enzyme catalyses the rapid oxidation of potassium ferrocyanide [Fe(CN)] to potassium ferricyanide [Fe(CN)]³ in the presence of H_2_O_2_. (b) In the absence of HRP, the conversion of ferrocyanide to ferricyanide is negligible or very slow, so most of the ferrocyanide remains in solution leads to the lower (“Lo”) glucometer readings.

### 3.2 Optimization and analytical sensitivity of the HRP mediated–ferrocyanide oxidation system

Before evaluating the analytical sensitivity of the glucometer-coupled detection platform, we first performed a proof-of-concept qualitative colorimetric screening of HRP activity and compared it to glucometer signal generation. This was performed to identify the concentration range over which recombinant HRP catalyses the ferrocyanide into ferricyanide in the presence of H_2_O_2_. We first investigated ABTS substrate-mediated chromogenic activity first at HRP concentrations of 1 nM – 10 µM (Fig. 2a). At 10 µM to 10 nM HRP concentrations range, the reaction underwent rapid green colour development within a minute of initiating the reaction (Fig. 2a), indicating efficient HRP-catalysed oxidation of ABTS at these concentrations. In contrast, 1 nM HRP generated a faint green colour within 2 – 5 min of the reaction time period, indicating noticeably slower kinetics. Simultaneously, the same HRP concentration ranges were subjected to ferrocyanide and H_2_O_2_ followed by glucometer measurements at 5, 10, and 30 min (Fig. S1). The highest difference between HRP and negative control was obtained at 5 min, prompting us to use 5 min for rest of the measurements in this manuscript. Noticeably, 1 nM HRP concentration provided a distinct glucometer response compared to negative control despite having a faint response in colorimetry. Based on this encouraging proof-of-concept screening, we subsequently performed limit-of-detection (LOD) analysis for HRP-mediated glucometer response.

**Fig. 2.**
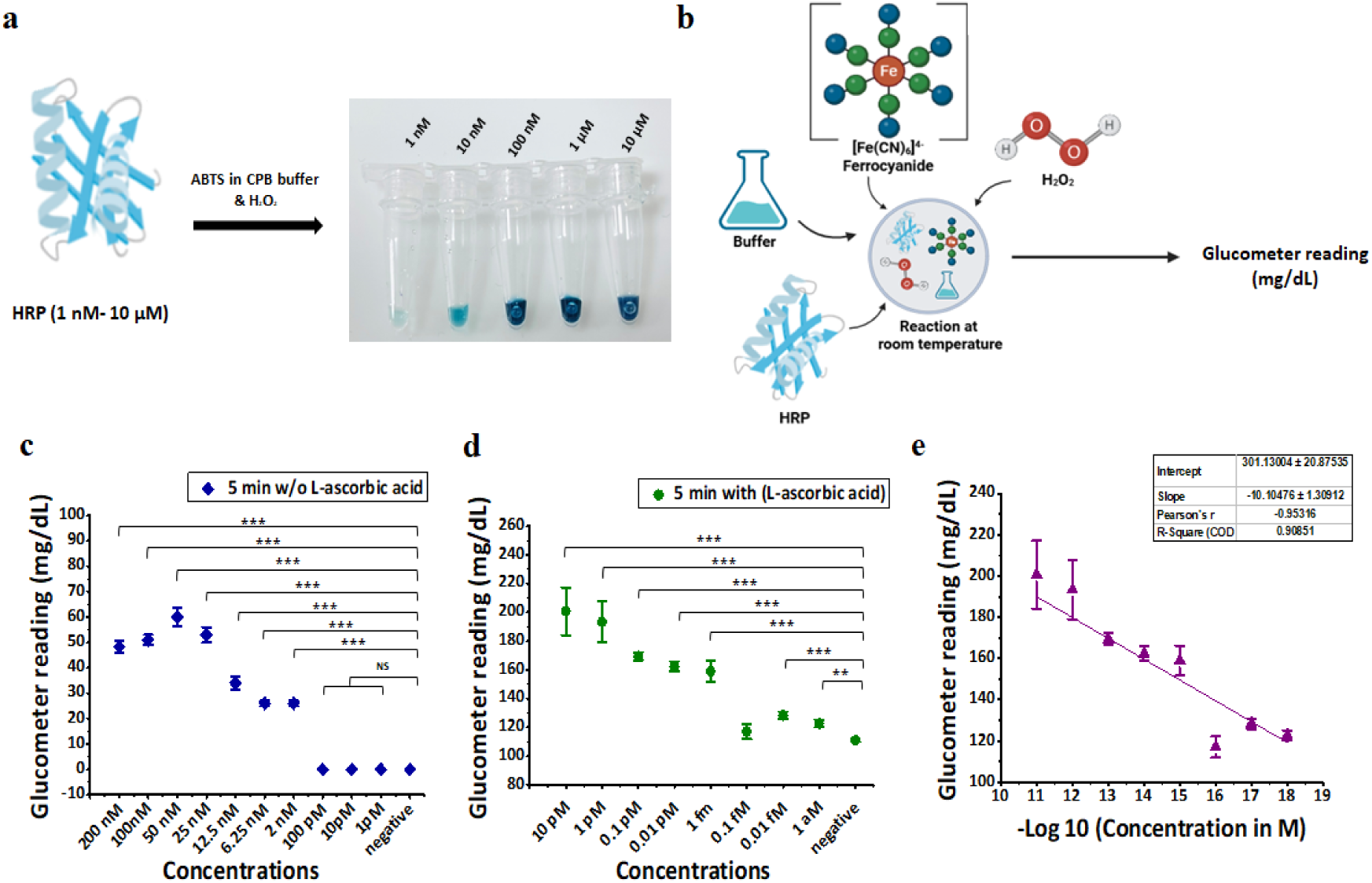
Establishment of HRP-based ferrocyanide oxidation assay for limit of detection (LOD) determination in PGM. (a) Colorimetric and oxidation activity of horseradish peroxidase (HRP) at varying enzyme concentration from 1 nM to 10 µM in citrate phosphate buffer pH 5.0, in the presence of 1.8 mM ABTS (2,2’-azino-bis(3-ethylbenzothiazoline-6-sulfonic acid)) and 10 mM hydrogen peroxide (H O). (b) Schematic illustration of the HRP based oxidation of ferrocyanide to ferricyanide in the presence of H_2_O_2_ for glucometer based-readout system. (c) Concentration-dependent glucometer measurement (mg/dL) across a range of HRP concentrations (200 nM – 1 pM). The assay contained 4 mM ferrocyanide and 5 mM of H_2_O_2_ in all conditions with 10 mM of potassium phosphate buffer pH 6.0. The negative control contained all the assay component except HRP and glucometer reading was recorded after 5 min of H_2_O_2_ addition. (d) Ascorbic acid-based signal amplification improves detection at the lower HRP concentration ranging from 10 pM to 1aM. The ferrocyanide based glucometer substrate was supplemented with 0.5 mM ascorbic acid to amplify the glucometer signal and extended the limit of detection (LOD) toward 1 aM HRP concentration. (e) Log-scale representation of panel d glucometer readings (mg/dL) are plotted against the –log10 of lower HRP concentrations. The line shows the linear regression fit, demonstrating a log-linear relationship between HRP concentration and glucometer signal across the tested range (R² and Pearson’s r indicated in the plot). Data represent [mean ± SD, n = 3].

In order to determine the LOD of recombinant HRP-mediated glucometer readout, we next screened a broad HRP concentration range (1 pM – 200 nM) while keeping buffer (PBS), redox mediator (ferrocyanide), H_2_O_2_ concentrations, and readout time (5 min) unchanged (Fig. 2b). An LOD of 2 nM and 2 – 200 nm dynamic range were achieved at which the glucometer response was differentiable from negative control (i.e., without HRP) (Fig. 2c). These results clearly demonstrated that HRP-mediated ferrocyanide to ferricyanide oxidation activity could be detected through a handheld glucometer in a concentration dependent manner. The encouraging outcomes thus firmly established a promising proof-of-concept for the first ever (to the best of our knowledge) glucometric platform for HRP activity, prompting us to investigate and explore further towards our ultimate goal, invertase-free glucometer-based ELISA activity.

### 3.3 Signal enhancement extends the analytical sensitivity of glucometer-HRP based detection

While the proof-of-concept experiment clearly demonstrated HRP-mediated glucometer readout, it pointed out the inability to detect HRP in the picomolar range. We presumed that the HRP based oxidation of ferrocyanide produced insufficient ferricyanide for signal generation in glucometer reading. To overcome this sensitivity limitation, ascorbic acid (AA) was introduced into the reaction as a signal amplification strategy. We anticipated that AA will re-convert ferricyanide to ferrocyanide through reduction, thus recycling the HRP substrate, and enhancing the glucometer signal. When attempted experimentally, the incorporation of AA indeed substantially enhanced the glucometer response, and extended the detectable concentration range (Fig. 2d). For instance, glucometer for 1 pM HRP, earlier indistinguishable from negative control (HRP(−)), remarkably displayed ∼200 mg/dL (compared to ∼117 mg/dL for HRP(−)) after AA introduction at 5 min measurement time point. The LOD improved from 1 nM to 1 aM. At the same time, it displayed a 6 orders of magnitude linear dynamic range for 1 aM to 10 pM concentrations (sensitivity -10.1 (mg/dL)(-log_10_(Molar))^-1^, we did not probe concentrations above 10 pM) that was earlier unachievable for AA-free assay (Fig. 2e). These outcomes validated our proposed strategy of AA-mediated ferricyanide substrate recycling. Collectively, these finding established the proof-of-concept of first ever glucometer-mediated HRP activity measurement along with a novel AA-mediated signal amplification to achieve ultrasensitive attomolar LOD with 6-orders of magnitude dynamic range.

### 3.4 Comparative evaluation of conventional ELISA and glucometer-coupled ELISA detection

Having demonstrated a glucometer-mediated HRP activity measurement, a commercial IL-6 ELISA colorimetric assay was compared against a glucometer-mediated ELISA readout (replacing the standard colorimetric reagent by ferrocyanide and H_2_O_2_ in phosphate buffer) (Fig. 3a). For establishing the quantitative range of the colorimetric assay, sandwich ELISA was performed to generate a linear regression curve using the supplier provided standard IL-6 in tenfold serial dilutions spanning six orders of magnitude from 1000 to 0.001 pg/ml alongside a “no analyte” control. In the colorimetric standard curve (A_450_ vs IL-6 concentrations), the absorbance decreased steadily with reducing IL-6 concentrations (Fig. 3b). The lower standards 0.1, 0.01 and 0.001 pg/mL gave absorbance values of A_450_ ∼0.18 – 0.1, values challenging to be reliably distinguished from negative control. Therefore, 1 pg/mL was identified as the LOD, matching with that of the supplier stated LOD. Overall, the colorimetric ELISA measurement indicated an expected concentration-dependent response, 1 – 1000 pg/mL as the working range, and a LOD of 1 pg/mL.

Subsequently, we evaluated whether the change of substrate to ferrocyanide would permit the commercial IL-6 ELISA kit response to be measurable with a glucometer. To assess this, experiments with conventional sandwich ELISA workflow (as above, with the exception of ferrocyanide being added instead of colorimetric substrate) was performed with and without AA addition and 5 min post-ferrocyanide addition as the measurement time point. Similar to colorimetric ELISA, glucometer time points were measured with IL-6 concentration range of 0.001 to 1000 pg/mL. Consistent with our proposed mechanism, glucometer readings progressively decreased with lowering IL-6 concentrations. The experiment without AA demonstrated a 0.1 – 1000 pg/mL as the working range with 0.1 pg/mL as the LOD that was one order of magnitude better than that of colorimetric ELISA (Fig. 3c). When performed in presence of AA, the LOD substantially improved to 0.001 pg/mL (1000-fold lower than that of colorimetric ELISA) (Fig. 3d). Additionally, a six orders of magnitude dynamic range (0.001 – 1000 pg/mL, slope -1.67 ± 0.10 (mg/dL)(-log_10_(concentration in pg/mL)^−1^) was achieved that was three orders of magnitude superior than that of colorimetric ELISA. The better LOD from AA-added experiments re-validated our hypothesis of ferricyanide recycling. Overall, these results demonstrated the first ever display (to the best of our knowledge) of an invertase/enzyme chemical conjugation-free glucometer-based ELISA detection of an antigen with a commercial ELISA kit and standard workflow. Additionally, our method achieved a 10 -1000 fold superior LOD (deending on AA use) and three orders of magnitude better dynamic range (with AA) compared to colorimetric ELISA. These outcomes identified our glucometer-based assay as an improved substitute for antigen detection compared to conventional colorimetric ELISA substrate and microplate reader.

### 3.5 Detection of LPS and DOX induced IL-6 Dynamics in THP-1 cells using conventional ELISA absorbance and glucometer reading

To evaluate the translational potential of the glucometer-based detection system for real-world clinical application, a series of experiments was designed to mimic physiologically relevant conditions, including cytokine induction in a cellular model (Lipopolysaccharides (LPS) and DOX-stimulated IL-6 production in THP-1 monocyte cells) and a spike-recovery assay in a complex biological matrix (Fig. 4). These experiments were performed to assess whether the glucometer-based substrate could reliably detect and quantify IL-6 under conditions more representative of clinical or biological samples, rather than under idealized buffer-only assay conditions. The THP-1 monocyte cells were first differentiated with PMA (phorbol 12-myristate-13-acetate) 100 ng/ml working stock concentration and subsequently stimulated with increasing concentrations of LPS 0.1, 0.5, 1, 2, and 10 µg in 96 well plate to induce -IL-6 secretion. Culture supernatants were assayed by conventional ELISA alongside the glucometer-based readout system, with the latter measured both with and without AA supplementation. Both the conventional ELISA and glucometer-based ELISA followed an identical protocol up to HRP-conjugated incubation, the workflows differ only at the substrate addition step. For glucometer reading, the substrate we use is a reaction mixture contains 4 mM ferrocyanide, 5 mM H_2_O_2_ and 10 mM potassium phosphate buffer, pH 6.0 was supplemented with or without 0.5 mM AA (Fig. 4).

**Fig. 4.**
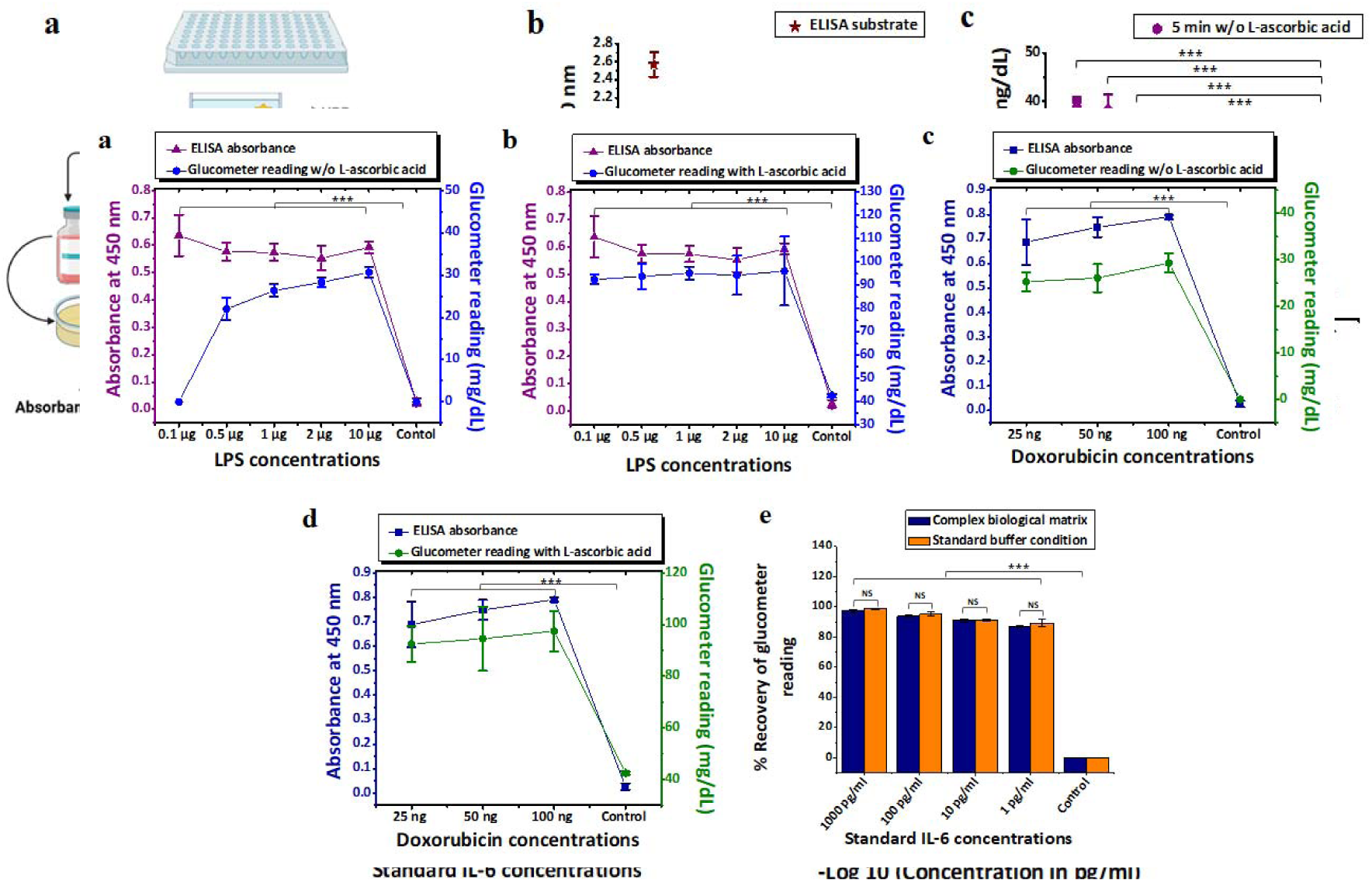
Glucometer-based detection of IL-6 released from THP-1 and spike-recovery analysis in biological matrix. (a) Glucometer reading and absorbance of IL-6 released from 100 ng/ml PMA-differentiated THP-1 cells treated with increasing concentrations of LPS (0.1, 0.5, 1, 2, and 10 µg), measured using the ferrocyanide-based glucometer substrate without ascorbic acid, shown along-side the corresponding conventional ELISA based absorbance. Control represents the untreated cells respectively. Reaction used potassium ferrocyanide (4 mM) and H_2_O_2_ (5 mM) where HRP oxidises ferrocyanide and the resulting potassium ferricyanide was measured in glucometer. (b) Glucometer reading of IL-6 released from THP-1 cells under the same LPS concentrations and reaction conditions shown in panel (a) in the presence of ascorbic acid (0.5 mM). (c) Glucometer reading and ELISA absorbance (450 nm) of IL-6 released from THP-1 cells treated with increasing concentrations of DOX (25, 50 and 100 ng/ml), measured without supplementation of ascorbic acid in ferrocyanide and H_2_O_2_ reaction mixture. (d) ELISA absorbance and glucometer reading of IL-6 released from THP-1 cells treated with same DOX concentrations as in panel (c), measured with supplementation of ascorbic acid (0.5 mM). (e) Recovery analysis of IL-6 different standard concentrations (1000, 100, 10, 0.1 and 0.001 pg/ml) spiked into a biological matrix consisting of 20% FBS and 80 mg/dL glucose in it, expressed as percentage recovery glucometer reading (mg/dL) relative to same standard glucometer reading done in potassium phosphate buffer pH 6.0. Glucometer reading was recorded after 5 min of addition of H_2_O_2_ (5 mM) and ascorbic acid (0.5 mM). Data represent [mean ± SD, n = 3].

Across the LPS concentrations tested, conventional ELISA showed that cells stimulated with 0.1 µg LPS produced the highest IL-6 absorbance signal A_450_ ∼ 0.66, whereas cells treated with 0.5 µg to 10 µg LPS gave a consistent absorbance A_450_ ∼ 0.58, indicating sustained IL-6 production across the tested dose range. In contrast, control cells not stimulated with LPS showed an absorbance of A_450_ ∼ 0.0, confirming that these cells did not produce IL-6 (Fig. 4a). The raw glucometer readings, obtained without AA supplementation, showed no difference in LPS concentration 0.1 µg treated cells was “Lo” same as control cells which was not treated with the LPS. In contrast, the LPS concentration ranging from 0.5, 1, 2 and 10 µg stimulated cells produced glucometer readings of approximately 20, 26, 30 and 45 mg/dL respectively (Fig. 4a).

To enhance the glucometer signal, the reaction mixture (4 mM ferrocyanide, 5 mM H_2_O_2_ and 10 mM potassium phosphate buffer, pH 6.0) was supplemented with 0.5 mM AA (Fig. 4b). Under these conditions, the glucometer readings increased markedly, the 0.1 µg LPS treated sample which previously produced glucometer reading “lo” now reached to ∼ 120 mg/dL. And cells stimulated with LPS concentrations 0.5, 2, 1, and 10 µg produced glucometer readings of approximately 145, 179, 165 and 160 mg/dL, respectively. In contrast the negative gave reading of ∼ 40 mg/dL, showing a clear difference between the positive and negative conditions. The glucometer reading in negative control elevated from “Lo” to ∼ 40 mg/dL because of free H_2_O_2_ oxidized the ferrocyanide to ferricyanide, AA is directly reducing ferricyanide to ferrocyanide generating the elevated glucometer signal (Fig. 4b).

In parallel, a DOX based-experiment was performed in which PMA-differentiated THP-1 monocytic cells were treated with increasing concentrations of DOX 25, 50 and 100 ng/ml to induced IL-6 secretion (Fig. 4c & d). The ELISA incubation steps and detection procedures, for both conventional ELISA and the glucometer-based ELISA (with and without AA), where identical to those described above for the LPS-stimulated experiments. The absorbance for DOX treated THP-1 cells induced a dose-dependent increase in IL-6 production measured by conventional ELISA absorbance. The absorbance at A_450_ is approximately 0.69, 0.74 and 0.8 respectively for 25, 50 and 100 ng/ml of DOX. In contrast, untreated control cells showed an A_450_ ∼ 0.0 indicating no detectable IL-6 production in the absence of DOX (Fig. 4c). The corresponding raw glucometer readings (no AA supplemented) followed a similar DOX concentration dependent trend, reflecting increased IL-6 production and, consequently, enhanced ferrocyanide oxidation and generation of ferricyanide. Cells treated with 25, 50 and 100 ng/ml of DOX produce glucometer readings of approximately 30, 33 and 53 mg/dL, whereas the negative control cells did remain “Lo” which closely mirroring the ELISA absorbance profile (Fig. 4c). In contrast when AA was supplemented in the reaction, the glucometer reading significantly increased at DOX concentration 25 and 50 ng/ml the glucometer reading was ∼ 135 and ∼ 130 mg/dL. Whereas the higher DOX concentration 100 ng/ml the glucometer reading rising to ∼ 150 mg/dL (Fig. 4d).

Collectively, the glucometer-based substrate ferricyanide reliably detected IL-6 secreted by THP-1 cells in response to both LPS and DOX, showing trends consistent with conventional ELISA absorbance and clearly discriminated stimulated from unstimulated control cells. These experiments demonstrate that the glucometer-based substrate system can reliably capture cytokine release directly from cells cultured in complex, protein and glucose-rich media, closely mimicking the physiological milieu of human serum. AA supplementation further amplified the glucometer signal, these finding suggest that this platform holds strong translational potential for monitoring cytokines in real patient samples, supporting its future application as a rapid, portable, low-cost alternative to spectrophotometric ELISA for monitoring cytokines release.

### 3.6 Spike-recovery analysis in a complex biological matrix

To evaluate the accuracy, reliability and matrix effect on the glucometer-based assay under more physiologically relevant conditions, a known IL-6 analyte of 1000 pg/ml serially diluted to 10, 0.1 and 0.001pg/ml was then spiked into a matrix containing 20 % FBS and 80 mg/ml glucose, and recovery was assessed. The matrix composition 20% FBS to emulate physiological serum protein content and 80 mg/ml glucose to reflect normal circulating body glucose levels was selected too closely mimic *in vivo* biological conditions, thereby enabling assessment of whether endogenous glucose in the sample matrix would interfering with the glucometer-based readout system.

For recovery assay, the standard ELISA protocol was followed, wherein the IL-6 antigen was mixed with reagent diluent and incubated to allow binding to the immobilized capture antibody. In the final detection step, the conventional chromogenic ELISA substrate was substituted with the ferrocyanide-based glucometer substrate, supplemented with 0.5 mM AA. Under these conditions, glucometer readings ∼99, 97, 95 and 94 mg/dL were obtained for IL-6 analyte concentration of 1000, 10, 0.1 and 0.001 pg/ml, respectively (Fig. 4e). In contrast, no antigen control, lacking IL-6, produced a markedly lower reading confirming the assay specificity. To further assess performance under physiologically relevant conditions, the same IL-6 concentrations series was then spiked into a matrix containing 20% FBS and 80mg/ml glucose solution, yielding glucometer readings of ∼ 98, 96, 95 and 93 mg/dL for 1000, 10, 0.1 and 0.001 pg/ml, respectively. Importantly, these closely paralleling glucometer readings obtained in the standard assay by maintaining the almost similar glucometer reading with minimal interference, confirming that presence of FBS protein and glucose did not substantially compromise assay accuracy and did not interfere in oxidation of ferrocyanide to ferricyanide in the presence of antigen for providing signal to glucometer. This supporting the robustness of this method for use in biologically complex sample matrices (Fig. 4e).

## 4. Conclusion

In this study, we developed and validated a ferrocyanide-based glucometer substrate as a low-cost, portable, effective and practical alternative to conventional chromogenic ELISA substrate for the quantitative detection of IL-6 both in purified standard preparations and in biologically relevant cell culture and spiked matrix systems. We first established the assay by colorimetric analysis of HRP overall a concentration range of 10 µM to 1 nM, using ABTS as the chromogenic substrate, with a colour change visible within 2 - 5 min of the reaction. We then applied the same HRP concentrations and uses ferrocyanide and H_2_O_2_ in the reaction instead of chromogenic substrate and recorded the glucometer readings at 10 and 30 min of time point. The glucometer reading difference in HRP positive and HRP negative conditions at both the time points, which reflects that HRP activity can be measured on a conventional glucometer. HRP oxidised the ferrocyanide in the presence of H_2_O_2_ and generate the ferricyanide which transfer electron/current to glucometer. The limit of detection (LOD), we tested the HRP from 200 nM to 1 pM without additives (no AA), the glucometer readings was distinguishable from the control only down to 2 nM. After AA supplementation the reaction signal enhance and LOD measurement reached from 10 pM to 1 aM, the glucometer reading remained significantly different from the negative control down to 1 aM. The glucometer reading plotted against the negative log_10_ [18 M] gave a linear calibration curve (R^2^ = [0.90851]), which extends the detection limit by approximately 100-fold.

Later, we performed a conventional ELISA for IL-6 detection with TMB as the substrate and generated a standard curve using IL-6 standards from 1000 pg/ml to 0.001 pg/ml. To transform the assay for a portable readout, we kept the ELISA procedure unchanged and replaced TMB substrate with glucometer substrate i.e., ferrocyanide, so that generation of ferricyanide from the oxidation of ferrocyanide produce signal that will be measured with a handheld glucometer. Using the same concentration range, the glucometer readings of the antigen-containing standard IL-6 differed from the control (no antigen) down to 0.1 pg/ml, and standards below this concentration could not be distinguishable from the control. In addition, we supplemented the reaction with AA, which extended the difference between IL-6-containing standards and control down to 0.001 pg/ml. Notable, negative log_10_ of the kit standard IL-6 concentrations yielded a highly linear relationship with the glucometer readout (R^2^ = [0.96472]). Confirming that the glucometer-based signal transduction can serve as a reliable quantitative readout system.

The biological relevance of this platform was further supported by its performance in cell-based induction models. In THP-1 cells stimulated with LPS (0.1, 0.5, 1, 2 and 10 µg) both conventional ELISA and the glucometer substrate detected IL-6 production across the tested concentration range, with the glucometer substrate showing a clear dose-responsive trend that closely paralleled ELISA absorbance. Similarly, in DOX-treated (25, 50 and 100 ng) THP-1 cells, glucometer readings tracked the dose-dependent increase in IL-6 secretion observed by conventional ELISA, indicating that the ferricyanide-based system is capable of detecting physiologically induced cytokine responses and is not limited to purified standard curve alone. Interestingly, the inclusion of AA in the glucometer substrate enhanced both the magnitude and dynamic range of the readout in the LPS and DOX model, suggesting that the AA may improve signal amplification or redox cycling efficiency. A key strength of this study is the spike-recovery analysis performed in a complex biological matrix containing 20 % FBS and 80 mg/ml glucose, designed to closely emulate physiological serum protein and circulating glucose conditions, respectively. The 99% to 96% recovery was obtained across the spiked IL-6 concentration range, together with the glucometer readings that obtained under standard assay conditions. These finding demonstrate that endogenous background coming from glucose in the biological matrix did not interfere with the accuracy of the glucometer-based readout.

This finding is particularly important, as it directly addresses a major theoretical limitation of glucometer linked biosensing platforms like glucose 80mg/dL, serum protein, and cell culture media component (specially glucose in Media) interference. Our finding supports the feasibility of applying this assay to real biological or clinical samples without requiring extensive sample pre-treatment or any glucose depletion steps from patient samples. Taken together, these results support the glucometer-based ferrocyanide oxidation and generation of ferricyanide as an electron donor for the glucometer-based ELISA. An alternative to conventional ELISA for IL-6 quantification, offering the advantages of low cost, portability, and compatibility with a widely available point-of care device, while maintaining acceptable linearity, sensitivity, and specificity even in glucose-and protein rich biological matrices. Future studies should focus on testing the glucometer - based ELISA against the clinical serum or plasma samples to establish its diagnostic utility relative to gold-standard ELSA methods.

## Acknowledgement

This work was supported by the Indo-French Centre for the Promotion of Advanced Research (CEFIPRA/IFCPAR) grant (Ref no 70T09-2), ANRF-ARG grant (ref no ANRF/ARG/2025/002756/LS), DST INSPIRE PhD Fellowship to Ms Saba Parveen (No DST/INSPIRE/03/2021/002361), and Mahindra University internal funding to “Interdisciplinary Centre for Nanosensors and Nanomedicine”. The authors are grateful to Prof Yajulu Medury (Vice-Chancellor of Mahindra University), Prof. Rajinder S. Chauhan, and Prof. Bishnu Pal for their encouragement and constant scholarly support.

